# Acetogenic O-demethylation enables phenylmethyl ether metabolism in mammalian gut microbiomes

**DOI:** 10.64898/2026.12.15.773371

**Authors:** Sarah J. Wolfson, Jennifer T. Aguilan, Simone Sidoli, Libusha Kelly

## Abstract

Human and animal diets are rich in compounds containing the phenylmethyl ether (PME) substructure, including lignin, plant polyphenols, and pharmaceuticals. Here, we demonstrate that acetogenic O-demethylation is widespread in the mammalian gut microbiome, metabolizing the methyl carbon of PMEs and contributing unrecognized acetate to the microbial community. We show *ex-vivo* human fecal microcosms generate acetate from kraft lignin as the sole organic carbon source, with the excreted acetate supporting downstream community metabolism. The model gut acetogen *Blautia producta* O-demethylates kraft lignin and syringic acid, a subunit of dietary polyphenols, co-expressing the Wood-Ljungdahl Pathway and novel methyltransferases while generating acetate. We identify candidate O-demethylating acetogens in mammalian microbiomes and define the largely uncharacterized class of methyltransferase-I proteins which mediate PME demethylation. Coupling O-demethylation to acetogenesis defines a distinct, noncompetitive niche in human and animal gastrointestinal tracts that moves recalcitrant carbon through the gut microbial food web. Acetogenic O-demethylation is a single metabolism which achieves several important functions in the gut, offering metabolic flexibility to bacteria, transforming PME plant and pharmaceutical compounds to more bioavailable metabolites, and producing acetate for the microbial community and the host.

**Graphical Abstract.:** Created in BioRender. Wolfson, S. (2026) https://BioRender.com/ykhjh0y

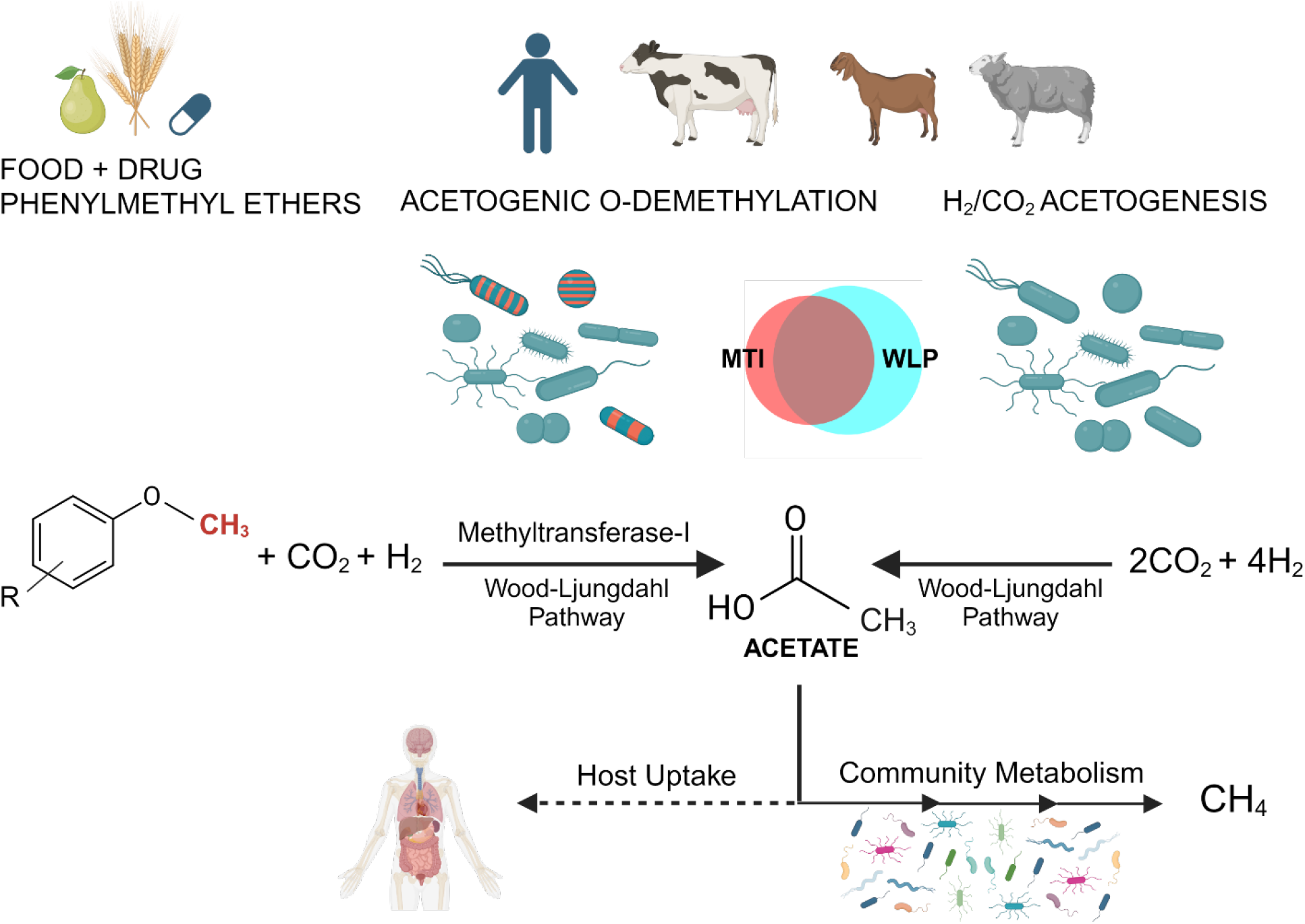

## Main

Bacterial O-demethylation of phenylmethyl ether (PME) food and drug compounds in the gut influences host health, but the biological mechanisms governing their chemical transformation are unclear. Anaerobic microbial communities in mammalian gastrointestinal tracts O-demethylate select small molecule dietary PMEs, improving bioavailability of polyphenols like antioxidants and endolignans^1–3^. Recently, gut microbial O-demethylation was also observed in small molecule pharmaceutical PMEs, and specifically mediated secondary genotoxicity to the anticancer drug etoposide^4^. In studies investigating PME metabolism in the human gut, the bacteria responsible for the O-demethylation step were consistently acetogens^1,4–8^. In more general studies looking at metabolites formed during PME metabolism by whole fecal communities, acetate is the main microbial byproduct^9^. Rich et al.^6^ posited acetogenesis as a possible strategy by which the acetogenic gut microbes *Blautia producta* and *Eubacterium limosum* demethylate 3-methoxytryamine to dopamine. The consistent link between acetate-generating bacteria and small molecule PME O-demethylation in the literature suggests a broader scale heterotrophic acetogenesis niche simultaneously driving PME biotransformation and acetate generation in the gut. We hypothesized that a unified mechanism for PME demethylation exists across mammalian gastrointestinal tracts driven by a specialized guild of acetogens that use a two-component metabolism coupling demethylation to acetogenesis.

In the human gut, PME demethylation has been reported mainly in studies of single small molecule PME biotransformations^1,5–8,10,11^. Herbivorous and omnivorous diets, however, are rich in diverse PMEs ranging in size and structure, from the heterogeneous polymer lignin to small molecule polyphenols including phenolic acids, flavonoids, stilbenes, and lignans. An average bartlett pear contains ∼380 mg lignin^12^, and livestock ruminant diets can contain between 1.9-9% lignin^13^. Despite its abundance in our diet, lignin is considered to be inert in the mammalian gut, acting as bulking fiber and passing unchanged^14^, though new evidence suggests its chemical structure undergoes deconstruction in humans^15^.

Acetogens have been identified in the human microbiome, but their role in the gut microbial community has focused on their capacity to consume H_2_ during reductive acetogenesis^16–19^. *Ex-vivo* human fecal experiments^20^ and *in-vivo* mouse models^19^ show that 25-33% of acetate in the gut is produced by acetogenic bacteria fixing H_2_ and CO_2_ via the reductive acetyl-coA pathway, or Wood-Ljungdahl pathway (WLP). However acetogens only facultatively rely on H_2_ and CO_2_ as sole substrates; they are also capable of directing diverse heterotrophic substrates to the WLP^21^. Acetogenic O-demethylation is an important strategy for bacterial energy conservation and carbon cycling in soils and sediments, termite guts, and the rumen^22^. In addition, acetogens are mixotrophic, simultaneously using the WLP to reoxidize electron carriers, reduced while undergoing fermentation, to increase energy yields^21^. In ruminant animals, acetogens demethylate lignin monoaromatic derivatives during both mixotrophic carbohydrate fermentation and during autotrophic acetogenic O-demethylation^23^.

Understanding the scope of acetogenesis in the human microbiome impacts our understanding of energy conservation in acetogenic bacteria as well as carbon availability and transfer through the microbial community. Acetogens alter the chemical environment of anoxic ecosystems, utilizing the fermentation waste product H_2_ and recalcitrant substrates like the methyl moiety in PMEs^22^. Their ability to couple the WLP to fermentation influences their fermentation output^21^, and their acetate excretion fuels downstream microbial cross-feeding^18^. In the human gut, bacteria coupling PME transformation to acetogenesis would introduce a new strategy for energy generation and source of acetate. Acetogenic O-demethylation could thus enable unrecognized metabolic flexibility to human gut commensal bacteria and a new axis to understand carbon transfer in the gut environment.

Degradation of PMEs by anaerobic bacteria was first demonstrated by Healy and Young in 1979^24^, and acetogenic O-demethylation was shown by Bache and Pfenning in 1981^25^, however the enzymes responsible have only been described in a handful of organisms. Characterized PME methyltransferase enzymes are part of a multicomponent O-demethylase system which mediates transfer of the methyl moiety of the PME to tetrahydrofolate and consists of two methyltransferases, a corrinoid protein, and an activating enzyme^26–31^. Methyltransferase-I, also referred to as MTI, *odmB*, and *mtvB*, is the initial subunit which cleaves the ether linked methyl moiety of PMEs, and has been identified in seven human gut commensal bacteria^1,4,32,33^.

Here we define a mechanism by which mammalian gut acetogens metabolize abundant PMEs. We demonstrate that human gut microbiota metabolize the methyl moiety of PMEs, ranging in size and structure, to acetate. We apply an acetogenic O-demethylation protein classification pipeline, augmented by new experimentally observed methyltransferases in a common human gut acetogen, to identify 55 human gut commensal bacterial isolates, 16 non-ruminant animal microbiome MAGs, and 70 ruminant animal microbiome MAG candidates for acetogenic O-demethylation, expanding the suite of acetogenic O-demethylating microbes. Our work demonstrates that acetogenic O-demethylation of dietary and xenobiotic compounds is a foundational function in the mammalian gut microbiome, forming a metabolic niche that contributes acetate to the microbial community.

## Results

### Lignin is metabolized to acetate and downstream metabolites by whole fecal communities

We first determined whether human gut microbial communities from healthy volunteers accumulated acetate and methane when incubated with lignin. Whole fecal microcosms were inoculated with freshly voided stool (1% w/v) and supplemented with 1% kraft lignin (w/v), a soluble form of lignin and surrogate for dietary lignin, as the sole organic carbon source. 79% of the aromatic rings in kraft lignin are methoxylated^34^. Fecal microcosms were incubated in chemically defined fecal slurry medium^35^ under an atmosphere of N_2_/CO_2_/H_2_ 80:15:5. H_2_ and CO_2_ was available in all culture conditions, as H_2_ is an obligate energy source and CO_2_ an obligate carbon source for acetogenesis: H_2_/CO_2_ acetogenesis requires 2CO_2_ + 4H_2_; acetogenic O-demethylation requires 1Ar-O-CH_3_ + 1CO_2_ + 1H_2_.

After 24 hours a mean of 1.58 mM acetate accumulated in lignin conditions, significantly more than the 1.10 mM in background controls (Fig. 1a). At 48 hours acetate increased to 1.82 mM in lignin fed microcosms, compared to 1.2 mM in background controls. In total, observed acetate increased by 1.18 mM when incubated with lignin and 0.69 mM in background. Acetate is a key intermediate metabolite in anaerobic ecosystems^36^. The observed acetate concentration at any point is the net of acetate excreted by acetogens and acetate consumed by the general community, not the absolute quantity of acetate generated by the microbial culture.

**Figure 1.**
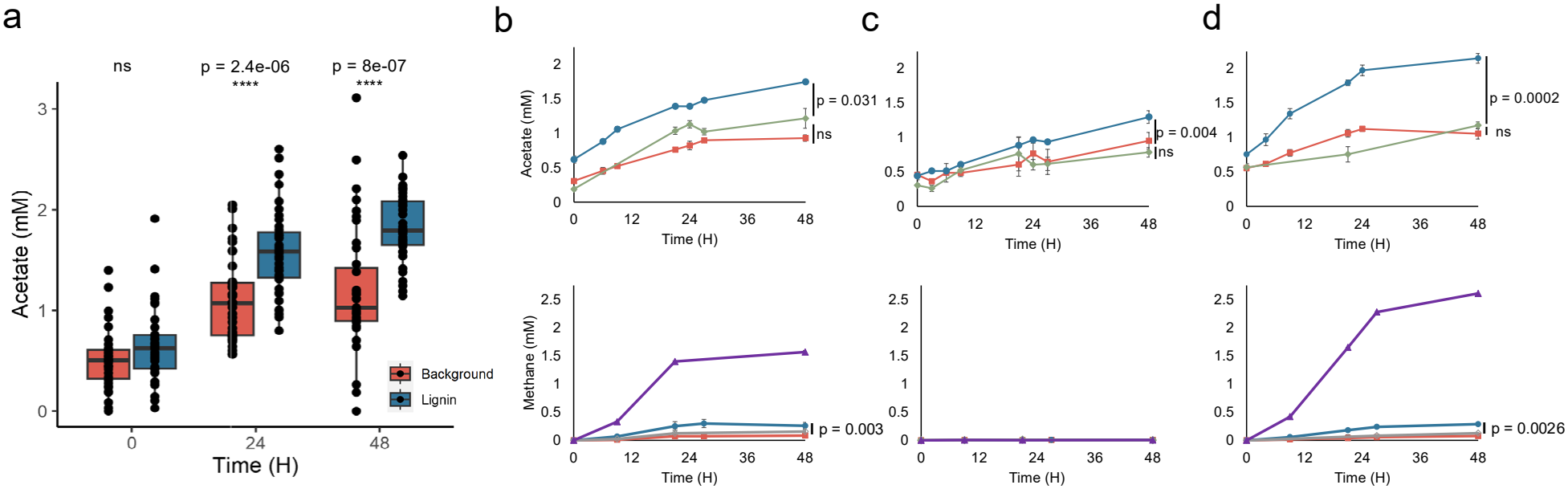
Human fecal microbiomes use lignin as a carbon substrate. **a.** Fecal microcosms accumulate ∼2 mM acetate during 48 hour incubation on lignin *in vitro* vs 1 mM acetate in the absence of lignin (background). *n* = 13 fecal microcosms from healthy volunteers x 3 biological replicates per volunteer and condition. Welch’s two-sample t-test, p-values shown. **b-d.** Time course of acetate and methane (mean ± s.d.) during individual fecal slurries from 3 volunteers supplemented with kraft lignin (blue circles), gallic acid (green diamonds), or no organic carbon (background, orange squares). *n* = 3 biologically independent replicates per condition.

Three acetate-accumulating samples were monitored more frequently for acetate concentrations as well as methane accumulation (Fig. 1b-d). Methane is a terminal metabolite in the gut, and its accumulation is a readout of the biodegradability of carbon substrates in anaerobic microbial communities^37^. Two additional control conditions were established for this experiment. Gallic acid, the demethylated product of syringic acid, was amended to a set of cultures at 1 mM to serve as a negative control for o-demethylating acetogenesis. Finally, a set of microcosms received 3 mM glucose to serve as a positive control for whole community metabolism to methanogenesis.

After 48 hours of incubation, acetate accumulation from lignin was significantly higher than gallic acid or background controls in all three volunteer microcosms. Acetate did not differ between background and gallic acid amended microcosms, indicating that gallic acid does not serve as a carbon substrate for human fecal microbiota under these conditions. Methane production was observed in 2 of the 3 volunteer microcosms (Fig. 1 b, c, d). In the two methanogenic volunteers, methane was significantly higher in lignin amended microcosms than in background controls. Further, in volunteer B (Fig. 1b), methane in lignin conditions (0.258 mM) was higher but not significantly different from methane in gallic acid microcosms (0.157 mM), while volunteer D methane from lignin (0.278 mM) was significantly higher than that from gallic acid (0.128 mM). Methane in gallic acid microcosms did not differ from that in background controls in either methanogenic volunteer. Glucose conditions, the positive control, resulted in significantly greater methane than all other conditions.

We interpret methane as a terminal metabolite of acetate cross-feeding in the human fecal microcosms. Methanogenesis in the human gastrointestinal tract is limited to reductive methanogenesis, using H_2_/CO_2_ substrate, and methylotrophy using methanol and methylamine substrate^38^. There is currently no evidence of acetoclastic methanogenesis or methanogenic PME methylotrophy in human microbiomes. Here, the acetogens demethylate ether linked methyl moieties from lignin, excreting acetate and making it available to the greater microbial community. Methane accumulation from lignin amended microcosms therefore confirms that the lignin carbon moves through the microbial food web.

### Blautia producta O-demethylates lignin using multiple methyltransferase-I class proteins

To understand the mechanism of lignin O-demethylation by gut microbial communities, we focused on the gut commensal *Blautia producta*. *B. producta* has been shown to O-demethylate dietary and endogenous small molecule PMEs^1,6,32,39^. *B. producta* is a generalist gut commensal, capable of fermenting a broad range of substrates as well as acetogenesis^40^. Like most acetogens, it is a facultative acetogen^21^. Here we incubated *B. producta* with kraft lignin, the positive PME control and lignin monomer syringic acid, and no organic carbon as a control for reductive acetogenesis. To force *B. producta* to grow via reductive acetogenesis rather than fermentation, chemically defined fecal slurry medium was modestly enriched using 2.5% beef extract and 2.5% yeast extract to supplement trace nutrients, but not fermentable substrate. H_2_/CO_2_ was available in the lignin and syringic acid cultures as necessary acetogenesis substrates. We therefore looked for differences between background vs experimental acetate accumulation and protein expression to distinguish H_2_/CO_2_ acetogenesis from O-demethylating acetogenesis.

Acetate accumulated at 24h in each condition, with 22.6 mM in the reductive acetogenesis control, 20.1 mM in the syringic acid positive control, and 16.9 mM in cultures receiving 0.1% w/v kraft lignin (Fig. 2a). No acetate was observed in killed controls. To distinguish H_2_/CO_2_ acetogenesis from acetogenic O-demethylation we compared protein expression during growth. 68 proteins were significantly overexpressed in lignin compared to H_2_/CO_2_, and 76 proteins were overexpressed in syringic acid compared to H_2_/CO_2_ (log_2_ fold change > 1.0; p < 0.05 (−log₂(p) > 4.32); Sup. Table 2). Because kraft lignin is comprised of soluble, heterogeneous large molecules with an average molecular weight of ∼10,000, its presence in culture changes the physical and chemical environment, reflected in numerous differentially expressed proteins. We pursued putative methyltransferase-I proteins by focusing on proteins containing the uroporphyrinogen decarboxylase (UroD) domain (Interpro IPR000257) that were differentially expressed during incubation with lignin and syringic acid.

**Figure 2.**
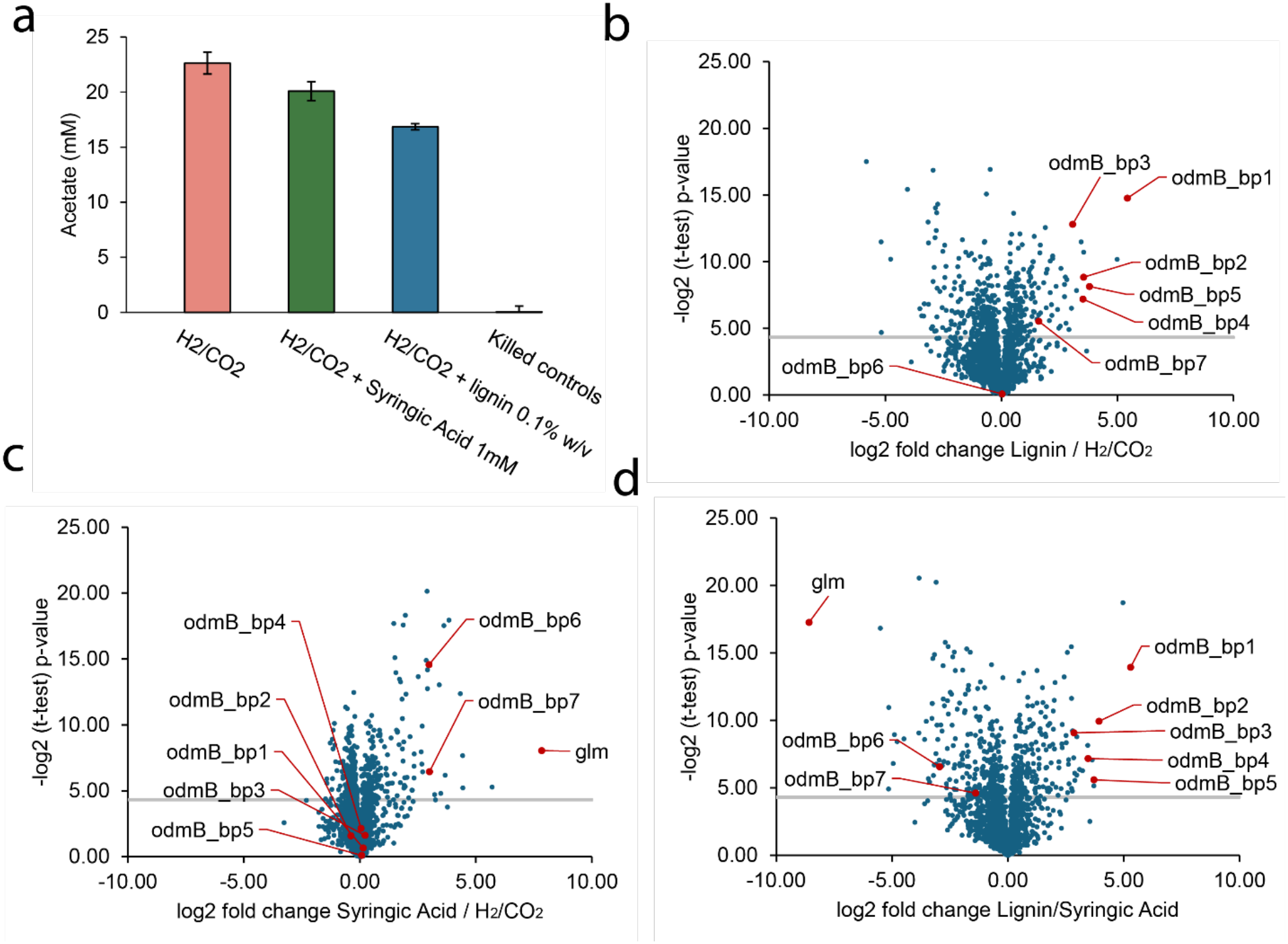
The human gut acetogen *Blautia producta* uses different suites of MTI proteins during lignin and syringic acetogenic O-demethylation. **a.** Acetate (mean ± s.d.) production by *B. producta* during H_2_/CO_2_ acetogenesis and when amended with the PMEs syringic acid or lignin. **b-d.** Volcano plots of differential protein expression during incubation with or without PME amendment. Grey line indicates significance cutoff of *p* <0.05 (4.32 when –log_2_ transformed). **b.** Lignin vs no organic carbon amendment (H_2_/CO_2_). Six proteins with a UroD domain were significantly overexpressed during lignin incubation, identified here as odmB_bp1-5,7. **c.** Syringic acid vs H_2_/CO_2_. Three proteins containing the UroD domain, including the previously identified *glm* and odmB_bp6-7 were overexpressed during incubation with syringic acid. **d.** Lignin vs Syringic Acid. odmB_bp1-5 were differentially expressed during lignin incubation, while odmB_bp6-7 and *glm* were associated with syringic acid incubation. *n* = 3 biologically independent incubations per condition.

In the positive control syringic acid cultures, the most highly differentially expressed protein was POP37811.1, a protein annotated as a uroporphyrinogen decarboxylase. Bess et al.^1^ observed its expression during RNA-Seq analysis of the plant PME secoisolariciresinol O-demethylation and named it guaiacol lignan methyltransferase, *glm*^1^ (Fig. 2c). Surprisingly, two additional proteins, QIB57733.1 (odmB_bp6) and QIB56134.1 (odmB_bp7), both annotated as uroporphyrinogen decarboxylases, were also among the most significant differentially expressed proteins during syringic acid metabolism. Of the 10 previously characterized PME O-demethylase proteins, 8 belong to the uroporphyrinogen-III-decarboxylase protein family as defined by Studenik et al.^26^ (Sup. Fig 1). Lacking a uniform nomenclature, the proteins have been annotated as MtvB^27^, *odmB*/*vdmB*/MTI/MT1^26,28,30,32,33^, and *glm*^1^ (Sup. Table 1). Here we refer to them collectively as *odmB*/MTI. Overexpression of uroporphyrinogen decarboxylase domain proteins during syringic acid metabolism suggested that *B. producta* contains other undiscovered O-demethylases in addition to *glm*. We therefore examined all proteins significantly overexpressed during syringic acid or lignin metabolism that were annotated as either uroporphyrinogen decarboxylases or “hypothetical protein” for protein sequence domain structure and structural homology to the 10 characterized O-demethylases.

During lignin metabolism, five of the 10 most highly expressed proteins relative to H_2_/CO_2_ metabolism contained the uroporphyrinogen decarboxylase domain (Fig. 2b, Sup Fig. 1a-e, Sup. Table 2). One of these 5 observed proteins, QMW80759.1, here odmB_bp5, is annotated in the *B. producta* genome as veratrol:corrinoid methyltransferase, a PME O-demethylating methyltransferase-I protein. The other four are annotated as either uroporphyrinogen decarboxylase, or annotated as “hypothetical protein”. Their shared domain structure with the methyltransferase-I proteins from *A. dehalogenans*, *M. thermoacetica*, *D. hafniense*, and *B. producta* supports their characterization as novel MTI proteins capable of demethylating kraft lignin (odmB_bp1-5,7) or syringic acid (*glm*, odmB_bp6-7). Notably, two proteins overexpressed during lignin metabolism are nearly identical to the two new methyltransferase proteins recently identified in *B. producta* MGR-PMF1^32^. odmB_bp1 shares 98% sequence ID with BpMT1b (WP_130181933.1), and odmB_bp5 shares 99% ID with BpMT1a (WP_130179455.1). The three proteins with specificity to syringic acid, *glm*, odmB_bp6, and odmB_bp7 (Fig. 2d), are the only expressed *B. producta* MTI that also contain the CmcU-like domain (Interpro cd03309). odmB_bp7 was overexpressed during both lignin and syringic acid metabolism, but was more highly expressed when *B. producta* was incubated with syringic acid (Fig. 2b-d). The 5 other experimental proteins overexpressed during lignin metabolism lack the CmcU-like domain (Sup. Fig. 1a-b).

To determine how predicted protein structure classifies the observed 7 *B. producta* proteins, and the previously observed *glm*, we compared predicted protein structure of our experimental MTIs with previously characterized MTIs using Alphafold2 (Fig. 3a-d). In accordance with the Interpro domain analysis, four types of methytransferase proteins emerged. The first group (Fig 3a) includes methyltransferase-I proteins from *A. dehalogenans*, *D. hafniense*, and *B. producta* as well as the 7 experimental proteins observed in Fig 2. RMSD values across pruned atom pairs in this group are less than 2 Å. OdmB_bp4 and OdmB_bp5 have the lowest number of matched pruned pairs in this group (Sup. Table 3), however when matched against one another their RMSD is 1.561 Å across all atom pairs. *M. thermoacetica’s* 2 characterized MtvB proteins, while also UroD-domain methyltransferase-I, have RMSD > 10 Å from the *A. dehalogenans* group (Fig. 3b, Sup. Table 3). The two *M. thermoacetica mtvB*’s are 389-390 aa, longer than the *A. dehalogenans*-type *odmBs*, which range from 321-344 aa.

**Figure 3.**
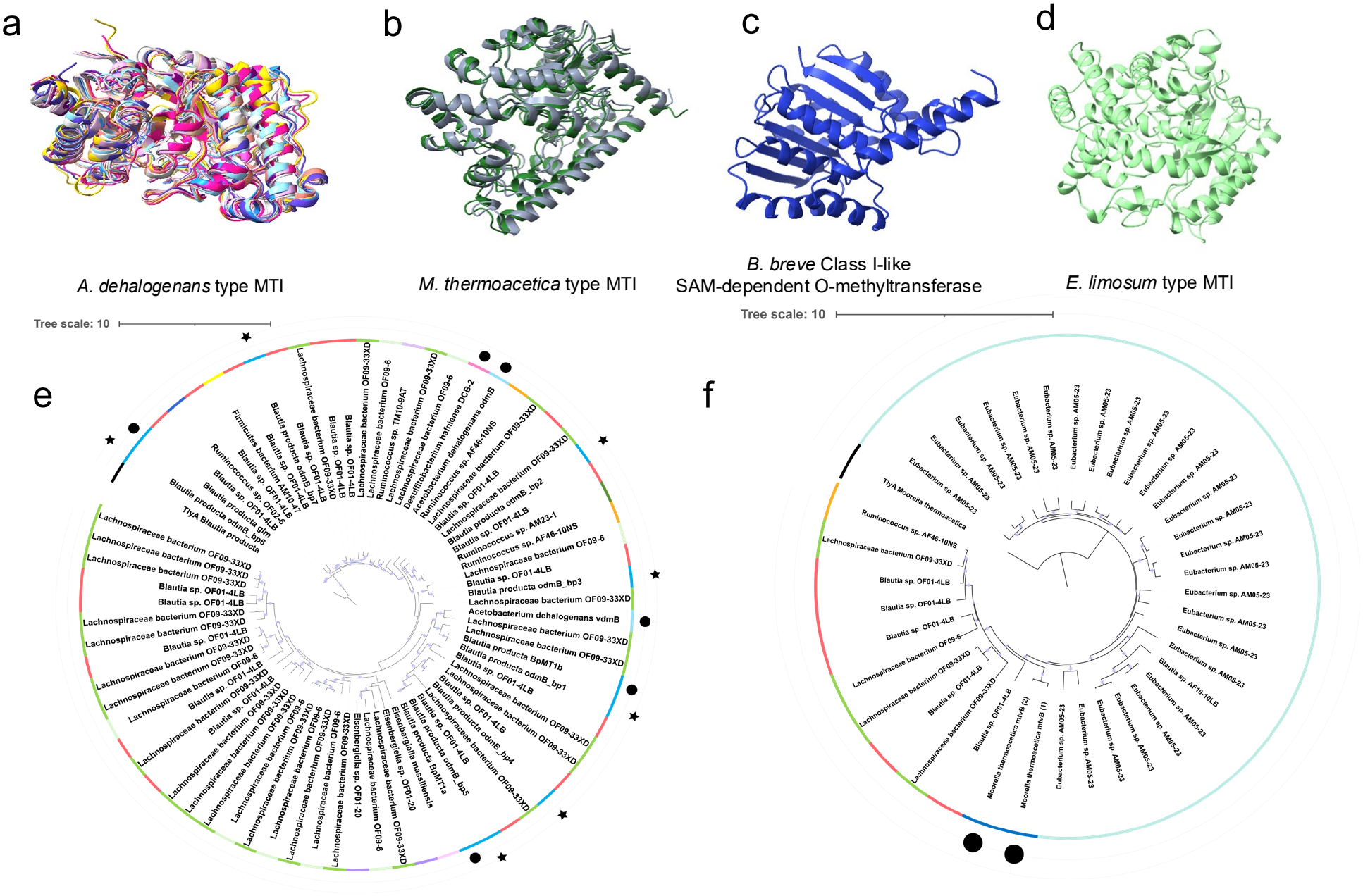
Human gut microbiome isolates carry methyltransferase-I. Predicted protein structure of experimental and reference methyltransferases (a-d). **a.** *A. dehalogenans*-type MTI includes proteins found in the reference acetogen *A. dehalogenans* as well as all observed *B. producta* experimental methyltransferases. **b.** *M. thermoacetica*-type MTI; **c.** *B. breve* Class-1-like SAM dependent methyltransferase; **d.** *E. limosum*-type MTI. **e-f.** Phylogenetic trees of methyltansferases identified via sequence homology in human gut isolate bacteria **e.** *A. dehalogenans*-type MTI; **f.** *M. thermoacetica*-type MTI. Circles, reference MTI; stars, experimental *B. producta* MTIs. *odmB* homologues colored by host isolate species.

Structural prediction analysis was also performed on more distantly related characterized O-demethylases to contextualize the suite of known proteins, including the new experimental proteins. The *Eubacterium limosum* PME O-demethylase^33^, though annotated as MTI, belongs to the methanol-cobalamin methyltransferase class and shares neither domain function nor structural similarity with the uroporphyrinogen decarboxylase-domain methyltransferase-I proteins (Sup. Fig. 1e, Fig. 3d). As an acetogen capable of PME O-demethylation, however, it shares function with the UroD-domain methyltransferase-I PME O-demethylation, and therefore is also part of the acetogenic O-demethylation functional guild.

### Diverse MT-1s are found across gut bacteria

To define the diversity and distribution of methyltransferase-I O-demethylases, sequence homology of the 10 previously characterized and 7 experimental *B. producta* sequences against a database of 1520 gut bacterial isolates^41^ was performed. Methyltransferase-I homologues are widely distributed across 16 genera of gut isolates (Fig. 3e-f). All 7 experimental *Blautia* proteins fall within the *A. dehalogenans* MTI group (Fig. 3e). The *A. dehalogenans* MTI homologues are almost entirely from *Blautia*, *Ruminococcus*, and Lachnospiraceae isolates. Human gut isolate hits to the *M. thermoacetica* type-MTI are found in diverse bacterial taxa and include sequences from *Eubacterium*, *Clostridium*, *Parabacteroides*, as well as *Blautia*, *Ruminococcus*, and other genera. *Eubacterium sp.* AM05-23 alone contains 29 MTI homologues (≤95% identity) in the *M. thermoacetica*-type methyltransferase-I tree, which is notable considering the characterized methyltransferase in *Eubacterium limosum*^33^ is not a *M. thermoacetica*-type MTI but rather is a methanol-cobalamin methyltransferase class protein. This analysis demonstrates that MTI homologues are incongruous with phylogeny at the genus level, reveals that a single bacterial strain can contain multiple classes of MTI proteins, and implies that O-demethylases can be shared via lateral gene transfer. Gut microbes harboring multiple classes and copies of MTI suggests that these genes are relevant to survival in the gut environment.

In contrast with the abundance and diversity of *A. dehalogenans* and *M. thermoacetica* MTI genes, our sequence homology search of *Eubacterium limosum* ZL-II methanol-cobalamin methyltransferase class protein yielded only one hit in the Zou et al.^41^ human gut isolate database, in *Eubacterium* sp. AM05-23, sharing 100% identity with the reference sequence.

Recently, *Bifidobacterium breve* INIA P734 was also found to contain the O-demethylase dmt734, capable of O-demethylating the isoflavone biochanin-A^42^. Domain and structure analysis revealed dmt734 belongs to the Class I-like SAM-dependent O-methyltransferase family (IPR002935), a type of O-methyltransferase distinct from the UroD-domain methyltransferase-I and the *E. limosum* methyltransferase (Fig. 3c, Sup. Fig. 1f).

*Bifidobacterium* are not acetogens; their genomes do not contain the Wood-Ljungdahl pathway. Dmt734 homologues are present in other isolates of the genus *Bifidobacterium* (Sup. Fig 2).

The *acs* gene cluster contains five biomarker genes specific to WLP, AcsA-E, which unite the carbonyl group with the methyl group in the WLP to form acetyl-CoA. AcsA-E, were not differentially expressed among the three conditions (Sup. Table 2). To determine whether the WLP was expressed during acetate generation (Fig 2a), we compared the raw reads of AcsA-E to the constitutively expressed housekeeping protein RpoB. The protein subunits in the *acs* cluster were expressed 6-18 fold higher than RpoB in all conditions (Fig. 4a). *B. producta* thus uses the WLP to generate acetate when supplemented with H_2_/CO_2_, kraft lignin, and syringic acid, in accordance with the observed acetate accumulation. Though the WLP was not significantly differentially expressed between conditions, we observed some variation in expression relative to RpoB among the three conditions. For example, AcsD, a subunit in the *acs* gene cluster methyltransferase branch, had higher expression in syringic acid and lignin cultures compared to H_2_/CO_2_ cultures. While higher methyl branch activity is plausible in cultures growing on a methyl donor, further investigation into WLP expression is necessary to distinguish regulation and expression during acetogenic O-demethylation and H_2_/CO_2_ acetogenesis.

**Figure 4.**
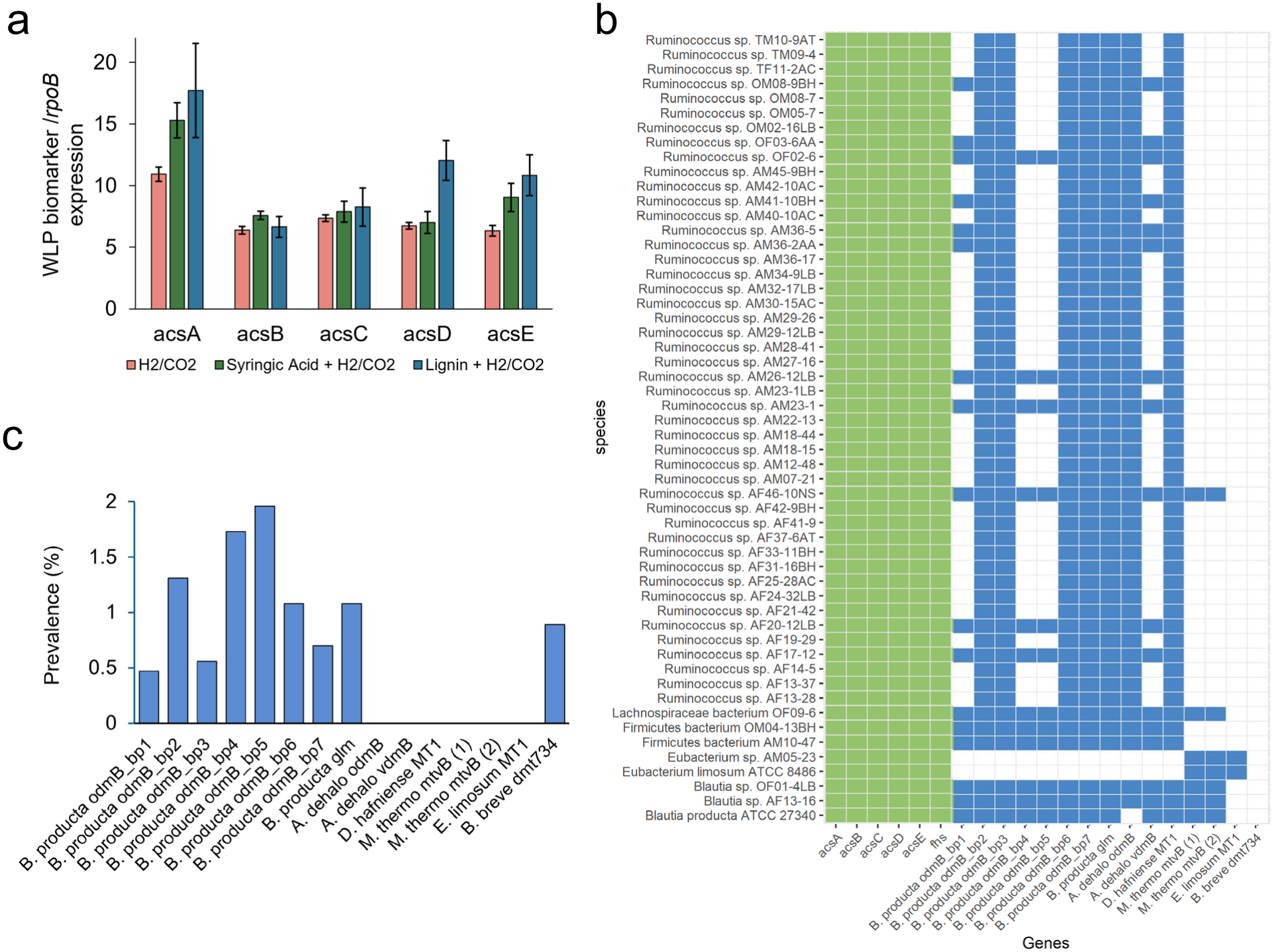
Human gut bacteria couple MTI to the Wood-Ljungdahl Pathway. **a.** *B. producta* overexpresses AcsA-E relative to the housekeeping protein RpoB while generating acetate from H_2_/CO_2_ alone and when amended with lignin and syringic acid. **b.** Acetogens capable of acetogenic O-demethylation in the Zou et al.^41^ gut bacterial isolate database, identified by the co-occurrence of WLP biomarker genes *acsA-E* + *fhs* (green) and at least one methyltransferase protein (blue). **c.** *B. producta odmB’s* are found between 0.47-1.96% prevalence in bacteria in 1,267 human gut metagenomic samples^43^. The non-acetogen *B. breve* methyltransferase is found at 0.89% prevalence.

Co-expression of the *acs* gene cluster with methyltransferases provides a scaffold upon which we can screen gut bacteria for acetogenic O-demethylation. Figure 4b displays gut isolate genomes containing all five *acs* gene cluster biomarkers, an additional WLP biomarker, *fhs*^44^, and at least one reference or experimental O-demethylase. Of the 1522 human gut bacterial isolates analyzed, including *B. producta* ATCC 27340, *E. limosum* NCIB 9763, and the Zou et al.^41^ isolates, 97 genomes contain the WLP biomarker genes and 55 also carry at least one MTI (Sup. Table 4). All putative acetogenic O-demethylating strains are *Blautia*, *Ruminococcus*, *Eubacterium*, or unclassified *Lachnospiraceae* and Firmicutes. The *A. dehalogenans* type MTI, which includes the *B. producta* MTIs, are prevalent among gut isolate acetogens, with *odmB_bp4* the least commonly carried. *M. thermoacetica mtvB* homolgoues were identified in 7 human gut isolates. There was no overlap between isolates containing the WLP biomarker genes and *B. breve* Class I-like SAM-dependent O-methyltransferase (Sup. Fig. 2). While other *Bifidobacterium* harbor homologues in their genome, its use is not coupled with acetogenesis, as the bacterial isolates with hits to the *B. breve* methyltransferase similarly do not contain the WLP.

Together, of the four types of microbial O-demethylases in the human gut microbiome, the *A. dehalogenans*-type MTI is the most common. Homologues of *B. producta* MTIs are found between 0.47% and 1.96% prevalence (Fig. 4c) among a database of 1,267 human gut microbiome metagenomes^43^. The *B. breve* Class I-like SAM-dependent O-methyltransferase is also present at 0.89% prevalence, while the *E. limosum* methyltransferase is so rarely found its percent is undefined. Among the human gut isolates analyzed, 18 have at least one PME methyltransferase but lack the complete suite of WLP biomarkers (Sup. Table 4). This suggests that non-acetogens, including *Bifidobacterium* and isolates from other genera, demethylate dietary PMEs but do not couple O-demethylation to acetogenesis.

The same sequence homology search was employed to discover acetogenic O-demethylating bacteria in ruminant livestock and zoo animal gastrointestinal tract metagenomic databases. The 10 previously characterized and 7 experimental *B. producta* sequences were searched against a database of 10,373 livestock ruminant animal gastrointestinal tract metagenome-assembled genomes^45^ (MAGs) and a database of 786 zoo animal oral and stool MAGs^46^.

Homologues were limited to gastrointestinal sample MAGs in which the 6 WLP biomarker genes co-occur. A sequence-similarity network of O-demethylases from those identified acetogenic MAGs revealed that the methyltransferases cluster by type, not by host animal (Fig. 5). Each cluster has representatives from human, ruminant, and zoo animal hosts.

**Figure 5.**
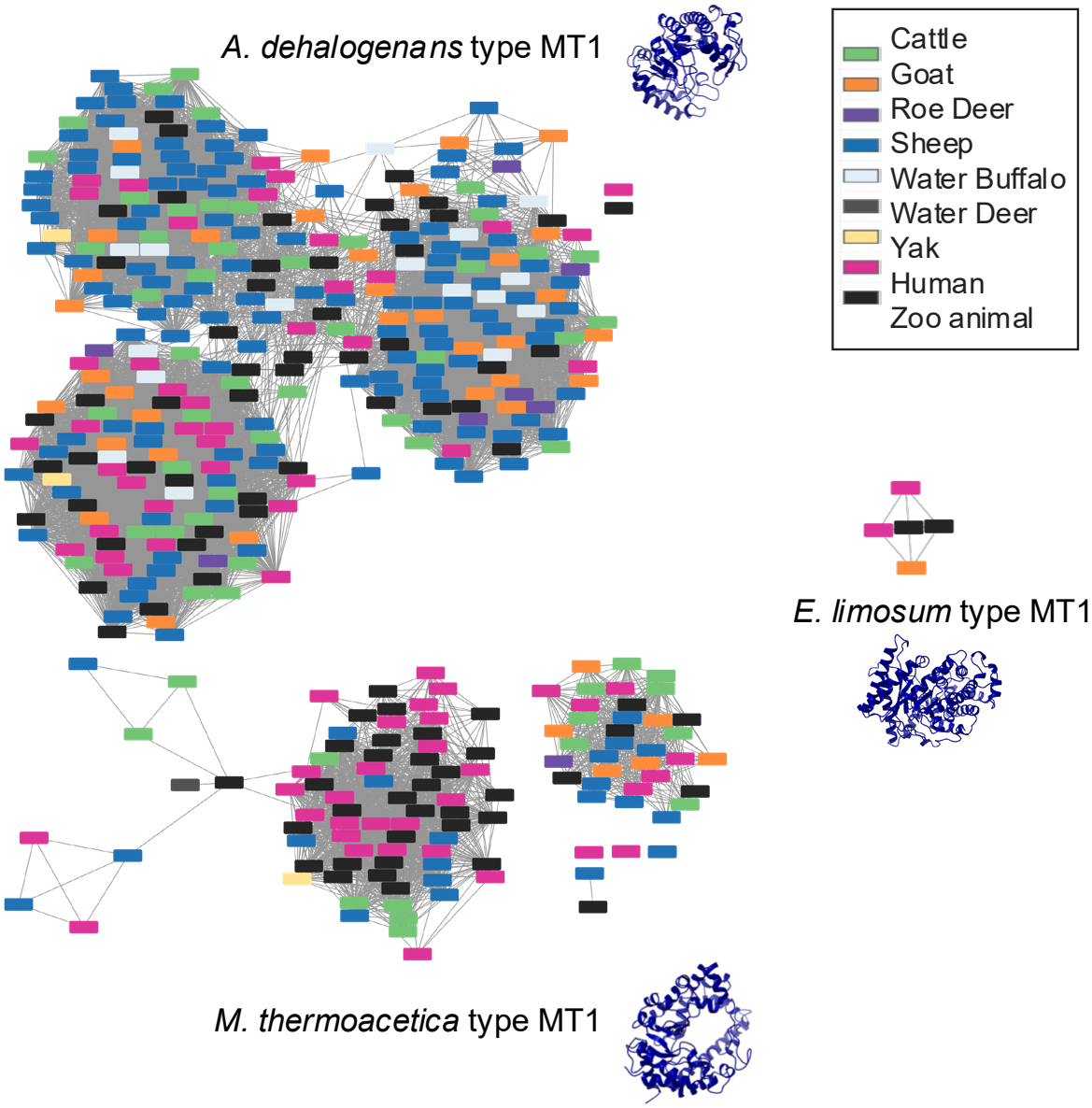
MTI homologues in O-demethylating acetogens cluster by methyltransferase type, not by animal host. Sequence similarity network of MTI homologues identified in human stool bacterial isolate genomes, ruminant animal MAGs, and zoo animal stool MAGs also carrying WLP biomarker genes separates genes by the methyltransferase type. Each cluster includes representative homologues from humans, ruminant animals, and zoo animals, colored by host animal.

We next contextualized MTIs by bacterial taxonomy, host animal, and evolutionary relationship. In contrast to the *odmB* homologues, which are not clustered by host animal (Fig. 5), the acetogenic O-demethylating bacteria in which the *odmB’s* are found are more closely related within host animal (Fig. 6a). Phylogenetic analysis of 41 core genes displays the diversity and evolutionary relationship of the 141 total O-demethylating acetogen genomes from human^41^, zoo animal stool, and ruminant livestock gut microbiomes. All human isolate bacteria, including *B. producta*, *E. limosum*, and the 53 identified here from the Zou et al. human gut isolate database belong to the class Clostridia. This is not unexpected; all reference genomes used to search for the WLP genes and MTI genes are also Clostridia. Human isolates (Fig 6, blue) are predominantly *Ruminococcus*, with few exceptions including *Blautia* and *Eubacterium*. Most human isolates identified as O-demethylating acetogens contain the *A. dehalo*-type MTI in single copy, with 7 of the 55 human isolates also carrying the *M. thermo*-type MTI. *Blautia* isolates are an exception, carrying 21 or 22 MTI genes, inclusive of the *A. dehalo*-type MTI and *M. thermo-*type MTI. The only human commensals we found to carry the *Eubacterium limosum-*type MTI are *Eubacterium limosum* itself and *Eubacterium sp.* AM05-23, which carry 36 and 24 copies of the *M. thermo*-type MTI, respectively, and a single copy of the *E. limosum*-type methyltransferase. MAGs from ruminant hosts displayed more phylogenetic diversity, with Lachnospiraceae, Eubacteriaceae, and other Clostridia, as well as multiple Oscillospiraceae, belonging to Gammaproteobacteria. In general, the ruminant MAGs also contain more methyltransferase copies on their genome. While the *A. dehalo*-type MTI remained the predominant methyltransferase found, the *M. thermo*-type is more prevalent among ruminant commensal genomes than in human-host isolates.

**Figure 6.**
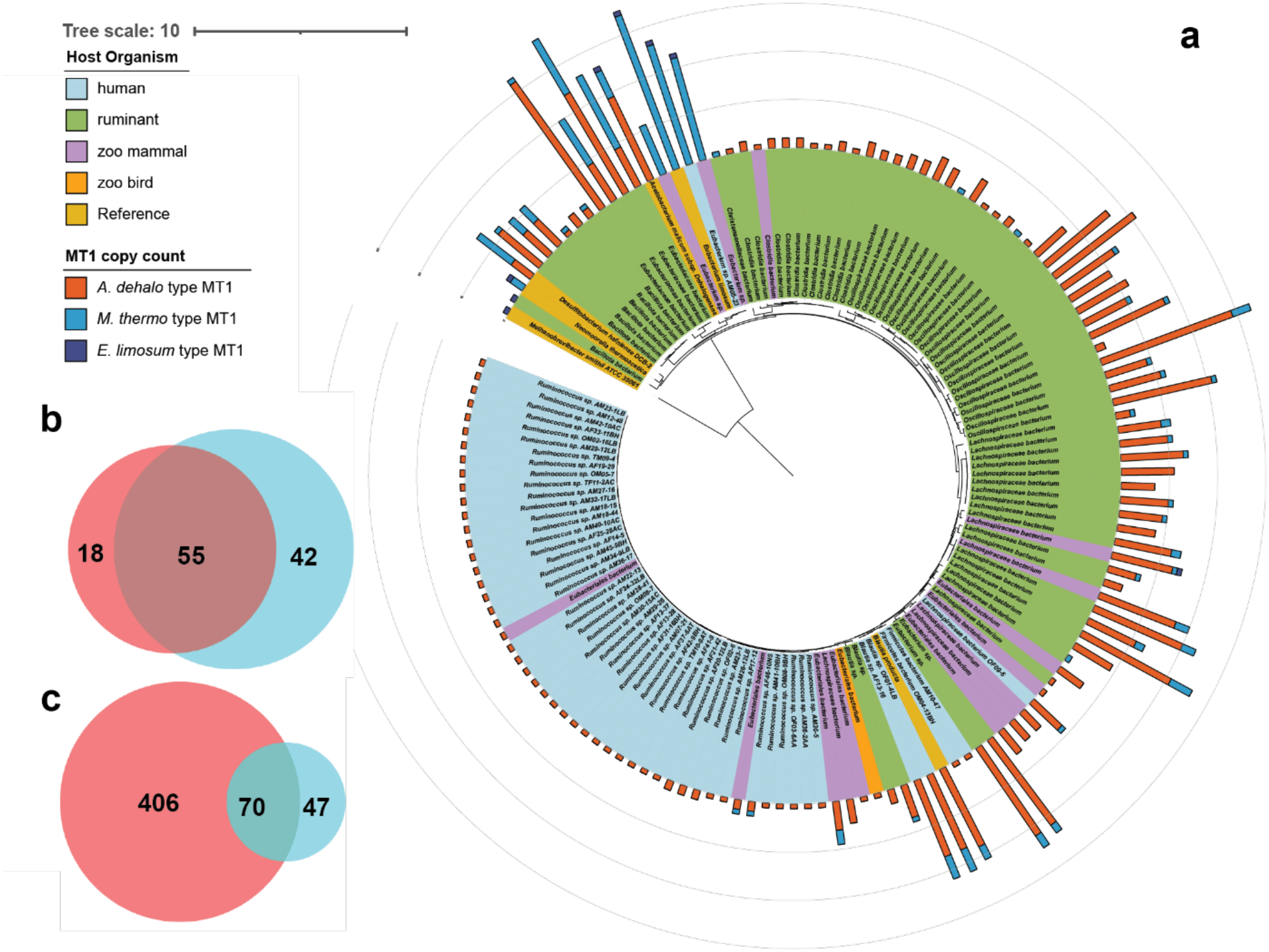
Mammalian commensal O-demethylating acetogens differ between human and ruminant animals. **a.** Phylogeny of identified O-demethylating acetogens reveals a separation between human commensal bacteria (blue), dominated by *Ruminococcus*, and rumen livestock commensal bacteria (green), dominated by Lachnospiraceae, Oscillospiraceae, and Clostridia. O-demethylating acetogens originating from zoo animal stool (purple) are interspersed between human and rumen genomes. The *A. dehalogenans*-type MTI (orange bars) is the most commonly carried methyltransferase among all identified O-demethylating acetogens, while the *M. thermoacetica*-type MTI (blue bar) is more common among ruminant commensal bacteria than human. Only five gut commensal bacteria carry the *E. limosum*-type methyltransferase (navy bar). No acetogen genomes contain the *B. breve*-type methyltransferase. **b, c.** Number of human (**b**) and ruminant (**c**) bacterial genomes carrying at least one MTI homologue (red circle) or the WLP (blue circle). Overlap indicates candidate O-demethylating acetogens.

Among 1522 human gut isolates, 97 are putative acetogens, with 55 also carrying MTI (Fig. 3b; Sup. Table 4). 18 of 1522 bacteria carry MTI but not the complete suite of WLP biomarker genes, indicating that these organisms can demethylate PMEs but do not couple O-demethylation to acetogenesis (Fig. 6b). These bacteria still cleave the ether-linked methyl group, liberating the carbon for unknown downstream metabolism. In the 10,373 ruminant MAGs analyzed, 476 carry MTI and 117 are putative acetogens (Fig. 6c), with an overlap of 70 O-demethylating acetogens.

## Discussion

Here we show that acetogenic O-demethylation is a second strategy by which acetogenic bacteria can make acetate in the gut, in addition to H_2_/CO_2_ reductive acetogenesis. Acetogenic O-demethylation is mechanism for PME transformation, acetate production, and fermentation support in the mammalian gut. The coupling of O-demethylation to acetogenesis defines a distinct, non-competitive niche in human and animal gastrointestinal tracts that moves recalcitrant carbon through the gut microbial food web and provides acetate for both the microbial community and the host animal.

For the mammalian host, O-demethylation is a critical step in activating dietary phenylmethyl ethers into bioactive compounds and increasing bioavailability^1,5–8,10,11^. For example, Bess et al.^1^ observed *B. producta* O-demethylates the dietary lignan SECO during transformation to the biologically active metabolites enterodiol and enterolactone, and recently showed that *B. producta* and *E. limosum* O-demethylate 3-methoxytryamine to dopamine^6^. Dietary PMEs have also been shown to alter short chain fatty acid concentrations in the human gut. Dietary supplementation with the plant PME berberine is associated with increased concentrations of the acetate, propionate, and butyrate^47^. Berberine was also shown to increase the concentration of acetate and upregulate the acetyl-CoA/butyryl-coA butyrate production pathway^48^. Until now, however, the microbial strategy and mechanism governing PME O-demethylation was unknown, and each dietary PME was studied in isolation. Here we show how acetogenic O-demethylation links dietary PME demethylation with acetate production from diverse PME structures, ranging from lignin to small molecules. By revealing lignin as a substrate for acetogenesis, our work expands PME methyl carbon contribution to acetate in the gut.

By studying the model gut acetogen *Blautia producta*, we identified a suite of PME-active methyltransferases. Differential MTI expression during lignin and syringic acid O-demethylation agrees with prior observations of PME substrate specificity by MTIs^28,29,32^. We did not necessarily expect to observe protein expression specific to syringic acid and lignin given that kraft lignin is comprised of syringyl and guaiacyl monomeric units in almost equal ratio^49^. Steric effects between the large PMEs in kraft lignin and MTI likely contribute to the different proteins expressed during lignin and syringic acid O-demethylation. Recently, Johnson et al.^32^ reported substrate range, regioselectivity, and kinetics of methoxyflavanoid O-demethylation by purified *B. producta* MRG-PMF1 proteins BpMTIa and BpMTIb, which share 99% and 98% amino acid sequence identity with odmB_bp5 and odmB_bp1, respectively. Their work on purified proteins supports our pipeline for O-demethylase identification and observation of substrate specificity among MTI enzymes.

We still do not completely understand what controls PME substrate specificity in methyltransferases. Kreher et al.^29^ found that deleting the N-terminal 150 aa of the *A. dehalogenans* MTIs expands the enzyme’s substrate range and increases activity by up to 20-fold. Here we determine that PME O-demethylases are comprised of groups of distinct proteins with different conserved domains and predicted structure. Further analysis of MTI type, substrate specificity, and kinetics can clarify enzyme-substrate interactions. In the context of the gut environment, it is likely that the diversity of MTIs provides a suite of O-demethylating activity to the microbial community, offering redundancy that will cover a range of plant and pharmaceutical PME substrates. From the bacterial perspective, modularity in the WLP coupled with different MTIs allows cells to exploit diverse PMEs for carbon and energy. The systematic analysis of PME acetogenic O-demethylation described here provides a unified framework for PME transformation in the gut.

In sum, acetogenic O-demethylation is a single metabolism which achieves several important functions in the gut. It offers metabolic flexibility to bacteria, regenerates reducing equivalents during fermentation, produces acetate for the microbial community and the host, and increases PME bioavailability to the host. While each individual acetogen might be present in low abundance, the energetic advantage conferred by mixotrophy may allow for a greater extent of acetogenic PME O-demethylating metabolism than relative abundance alone would suggest.

Acetogenic O-demethylation is a widespread functional niche across mammalian hosts, providing metabolic flexibility to gut bacteria and contributing the key substrate acetate to support gut microbiome structure and metabolism.

## Data availability

Data supporting the findings of this study are available within the paper and Supplementary Information. No custom computer code was used to generate results reported in the paper. Correspondence and requests for materials may be addressed to L.K. Source data are provided with this paper.

## Materials and Methods

### Chemicals

Kraft lignin, gallic acid, and syringic acid were obtained from Millipore Sigma (lignin, alkali, low sulfonates, 471003; gallic acid G7384; syringic acid S6881). Meat peptone was obtained from Thermo Scientific (91079-38-8) and yeast extract was obtained from Gibco (Bacto Yeast Extract, Gibco, Thermo Scientific 212750).

### Human faecal microcosm PME metabolism

The ability of a complex fecal microbiome community to accumulate acetate when provided kraft lignin as the sole organic carbon source was determined in faecal microcosms. Freshly voided faecal samples from 13 volunteers with no known health conditions and who had not used antibiotics within 6 months were used as inocula. This study was approved by the Einstein Institutional Review Board (IRB no. 2013– 2895). Separate microcosms were established for each of the 13 volunteers with 1% feces (wt/vol) in defined human gut chemical medium^1^.

Briefly, media was prepared under anoxic conditions by boiling and sparging with ultra-pure (99.9%) nitrogen flowed over a heated copper catalyst to remove impurities, using the following final concentrations: 9 mM Na_2_HPO_4_, 31 mM NaH_2_PO_4_, 24 mM NaHCO_3_, 0.3 mM (NH_4_)2SO_4_, 14.4 mM NaCl, 25 µM riboflavin, 20.5 µM CaCl_2_ꞏ2H_2_O, 50.5 µM MnCl_2_ꞏ4H_2_O, 98.4 µM MgCl_2_ꞏ6H_2_O, 4.2 µM CoCl_2_ꞏ6H_2_O, Widdel trace elements and vitamins^2^, and 0.77 µM (0.5 µg ml−1) hemin. The fecal sample was homogenized in 10 ml of medium with sterile glass beads by vigorous shaking and added anoxically to the base medium to a final concentration of 1% feces (wt/vol). Microcosms (24 ml) were grown in 30-ml serum bottles under an 80:15:5 N_2_/CO_2_/H_2_ atmosphere, sealed with butyl rubber stoppers and aluminum crimps, and incubated at 37 °C. All conditions were established in triplicate. Microcosms receiving kraft lignin were amended at 1% w/vol. Background controls received no organic carbon amendments. Liquid samples (0.5 mL) were extracted using sterile anoxic technique at 0, 24, and 48 hours.

To observe acetate concentrations at a finer time scale and determine whether methane, a terminal metabolite in the human gut environment, accumulates in conditions amended with kraft lignin, a subset of microcosms from three volunteers with additional conditions were established. In addition to Kraft lignin and background control conditions, two additional control conditions were established. Gallic acid, the demethylated product of syringic acid, was amended to a set of cultures at 1 mM to serve as a negative control for O-demethylation.

Finally, a set of microcosms received 3 mM glucose to serve as a positive control for whole community metabolism to methanogenesis. Microcosms were sampled at 0, 6, 9, 21, 24, 27, and 48 hours.

### Chemical analysis

#### Acetate analysis

0.5mL sample was immediately placed into 0.25mL methanol. Internal standard 2-ethylbutyrate was added to a final concentration of 1 mM. Samples were stored at -80°C until analysis.

Samples were centrifuged to pellet particulates and the supernatant was filtered through a 0.22 uM nylon membrane (Spin-X, Corning). HPLC analysis was performed on Agilent 1200 HPLC equipped with a Hi-Plex H column at 60°C using 5 mM H_2_SO_4_ buffer.

#### Methane analysis

Gaseous methane was sampled from the headspace of microcosms from three volunteers. 0.5 mL headspace was removed from microcosms with a gas-tight syringe and stored in glass serum vials sealed with butyl rubber stoppers and crimped until analysis. Samples were analyzed on an Agilent 6890N gas chromatograph equipped with a DB-1 column (Agilent) and Agilent 5975 inert mass spectrometer.

#### *B. producta* PME metabolism

*Blautia producta* ATCC 27340 (DSM 2950) cultures were grown in a modified chemically defined medium to mimic the gut chemical environment^1^. Media was enriched with the addition of 2.5% meat peptone and 2.5% yeast extract to supplement nutrients while contributing minimally to organic carbon substrates. Cultures were grown in sealed 30 mL serum vials under 80:15:5 N_2_/CO_2_/H_2_ atmosphere using strict anoxic sterile technique and supplemented with kraft lignin (0.5% w/v) or 1 mM syringic acid. Control cultures received no supplemental organic carbon substrate, and heat-killed controls were autoclaved thrice over 3 consecutive days. All conditions were established in biological triplicate. Liquid samples were extracted for acetate and proteomic analysis. Cultures were sampled at 21 hours for acetate analysis and protein expression analysis.

#### Differential protein expression analysis and methyltransferase-I identification

Protein was isolated from *B. producta* culture samples according to Stransky et al^3^. Samples were resuspended in 10 µl of 0.1% TFA and loaded onto a Dionex RSLC Ultimate 300 (Thermo Scientific), coupled online with an Orbitrap Exploris 480 (Thermo Scientific). Chromatographic separation was performed with a two-column system, consisting of a C-18 trap cartridge (300 µm ID, 5 mm length) and a picofrit analytical column (75 µm ID, 25 cm length) packed in-house with reversed-phase Repro-Sil Pur C18-AQ 3 µm resin. To analyze the proteome, peptides were separated using a 60 min gradient from 4-30% buffer B (buffer A: 0.1% formic acid, buffer B: 80% acetonitrile + 0.1% formic acid) at a flow rate of 300 nl/min. The mass spectrometer was set to acquire spectra in a data-dependent acquisition (DDA) mode. Briefly, the full MS scan was set to 300-1200 m/z in the orbitrap with a resolution of 120,000 (at 200 m/z) and an AGC target of 5x10e5. MS/MS was performed in the orbitrap using the top speed mode (2 secs), an AGC target of 1x10e4 and an HCD collision energy of 30.

Raw files were searched using Proteome Discoverer software (v2.5.0.400, Thermo Scientific) using SEQUEST search engine and the NCBI taxid *33035 Blautia producta* to identify proteins. The search for total proteome included variable modification of N-terminal acetylation, methionine oxidation, asparagine or glutamine deamidation, and fixed modification of carbamidomethyl cysteine. Trypsin was specified as the digestive enzyme with up to 2 missed cleavages allowed. Mass tolerance was set to 10 pm for precursor ions and 0.2 Da for product ions. Peptide and protein false discovery rate was set to 1%. Following the search, data was processed as previously described^4^. Briefly, proteins were log2 transformed, normalized by the average value of each sample and missing values were imputed using a normal distribution 2 standard deviations lower than the mean. Proteins were analyzed for differential quantities in the PME vs H_2_/CO_2_ conditions to identify those expressed during PME metabolism. Statistical regulation was assessed using heteroscedastic T-test (if p-value < 0.05). Data distribution was assumed to be normal but this was not formally tested. The mass spectrometry proteomics data have been deposited to the ProteomeXchange Consortium via the PRIDE^5^ partner repository with the dataset identifier PXD085784.

Amino acid sequence of proteins overexpressed during either kraft lignin or syringic acid metabolism were analyzed using InterPro^6^ protein classifier to determine domain structure. Proteins containing the uroporphyrinogen decarboxylase domain (Interpro IPR000257) were considered putative methyltransferase-I proteins. Structural prediction of putative MTIs was performed using ColabFold^7^ (AlphaFold2 + Alphafold2-multimer). Alphafold2 predicted structure models were visualized using ChimeraX and aligned to the reference methyltransferase-I proteins to determine structural similarity.

### Mammalian gut microbiome genomic analysis

Bacterial genomes from human, ruminant animal, and zoo animal feces were searched for co-occurrence of the Wood-Ljungdahl Pathway and methyltransferase gene homologues. For human gut microbes, 1,520 nonredundant bacterial isolate genomes from the Culturable Genome Reference database^8^ (NCBI BioProject PRJNA482748) were queried. For ruminant animals, we searched 10,373 metagenome-assembled genomes^9^ from the gastrointestinal tract of dairy cattle (*Bos taurus*), water buffalo (*Bubalus bubalis),* yak (*Bos grunniens),* goat (*Capra aegagrus),* sheep (*Ovis aries),* roe deer (*Capreolus pygargus*), and water deer (*Hydropotes inermis)* (NCBI BioProjects PRJNA657455 and PRJNA657473; https://rummeta.njau.edu.cn; DOI: 10.6084/m9.figshare.14176574). A database of 786 saliva and fecal MAGs from 45 animal species in the Saarbrücken Zoo was also included to identify putative O-demethylating acetogens in non-human or ruminant animals^10^.

The *acs* gene cluster (*acsA-E)*, encoding the carbonyl branch of the pathway and unique to organisms using the WLP, was used as the base biomarker for WLP^11^. Formyltetrahydrofolate synthase (*fhs*) from the methyl branch was also included as an additional marker of acetogenesis, as it is used as a biomarker for acetogens in conjunction with *acsB* in PCR-based genomic analysis^12,13^. To identify genomes containing all 6 WLP biomarker genes, separate reference protein databases of each gene were constructed from 94 microbes containing the WLP identified by Adams et al.^11^. Reference acetogenic *acsA-E* and *fhs* sequences were aligned using MUSCLE^14^ (MUSCLE 3.8), and alignments were used to construct hidden Markov models (HMMs) using hmmbuild with default parameters (hmmer 3.3.2)^15^. The six HMMs were searched against query bacterial genomes using hmmsearch with a stringent cutoff of 1 × 10^−10^. Genomes in which all six biomarker genes co-occur were considered acetogens.

#### PME methyltransferase homologues in mammalian gut microbiomes

The 10 previously characterized PME methyltransferase proteins and 7 experimental *B. producta* methyltransferases expressed in this study were used as reference sequences. Accessions and annotations for the reference and experimental sequences can be found in Sup. Table 1. A BLASTP^16^ search of the 17 PME methyltransferase sequences was conducted against the human bacterial isolates, ruminant animal gastrointestinal tract MAGs, and zoo animal MAGs with a maximum threshold of 1e^-10^, alignment length ≥ 200, and bitscore ≥ 100.

### Phylogenetic Analysis

#### *odmB* trees

Human gut isolate *odmB* sequences were clustered at 95% sequence ID using uclust v11^17^. The A. dehalogenans-type and M. thermoacetica-type *odmB* reference and experimental sequences were added to the clustered hits. *tlyA* family rRNA (cytidine-2’-O)-methyltransferase from either *B. producta* or *M. thermoacetica* was used as the outgroup. Sequences were aligned using MUSCLE^14^ (MUSCLE 3.8). Trees were constructed using IQ-TREE^18^ web server with standard parameters and visualized using iTOL^19^.

#### Multihost Phylogenetic Tree

The phylogeny of human stool, ruminant gut, and zoo stool bacterial genomes capable of acetogenic O-demethylation was analyzed using markerfinder^20^. Briefly, markerfinder searches bacterial genomes against 41 universal phylogenetic marker gene^21^ HMMs^15^, concatenates alignments made with Clustal Omega^22^, and constructs a tree using IQ-TREE^23^ with ultrafast bootstraps. *Methanobrevibacter smithii* ATCC 35061 (GCF_000016525.1), the methanogenic archaea found in human microbiomes, served as the outgroup. The tree was visualized using iTOL^19^.

#### Sequence Similarity Network

Bacterial genomes in the Zou et al. human fecal bacteria isolate collection, zoo animal fecal MAG, and ruminant animal fecal MAG databases were searched for gene homologues to the WLP biomarkers and MTIs. Methyltransferase homologues limited to those from acetogenic bacteria containing the 6 WLP biomarker genes were included in the network. Separate networks were constructed for the methyltransferase-I*, A. dehalogenans*-type and *M. thermoacetica*-type combined, and *E. limosum* MTI. Homologous sequences from each database were separately aligned using MUSCLE5^24^ and clustered at 70% ID using uclust v11^17^. The 3 clustered files were then combined and 17 reference MTI sequences were added. Sequence similarity networks were created with the Enzyme Function Initiative Enzyme Similarity Tool v109^25^ using thresholds of 1e^-5^ and 30% ID for MTIs and 45% ID for *E. limosum*-type methyltransferases. Networks were visualized using Cytoscape v3.10.3^26^.

---

**Supplemental Figure 1.**
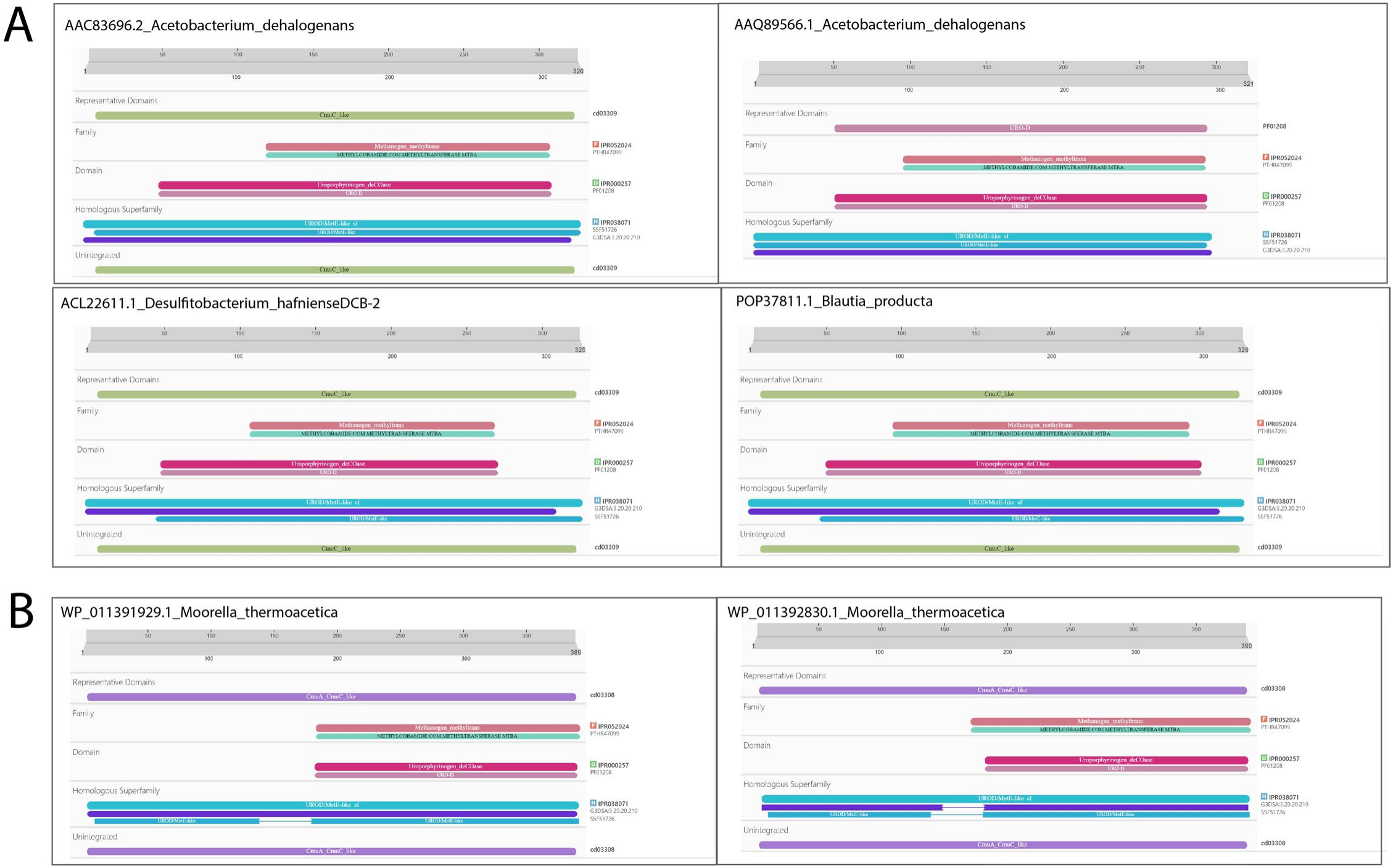
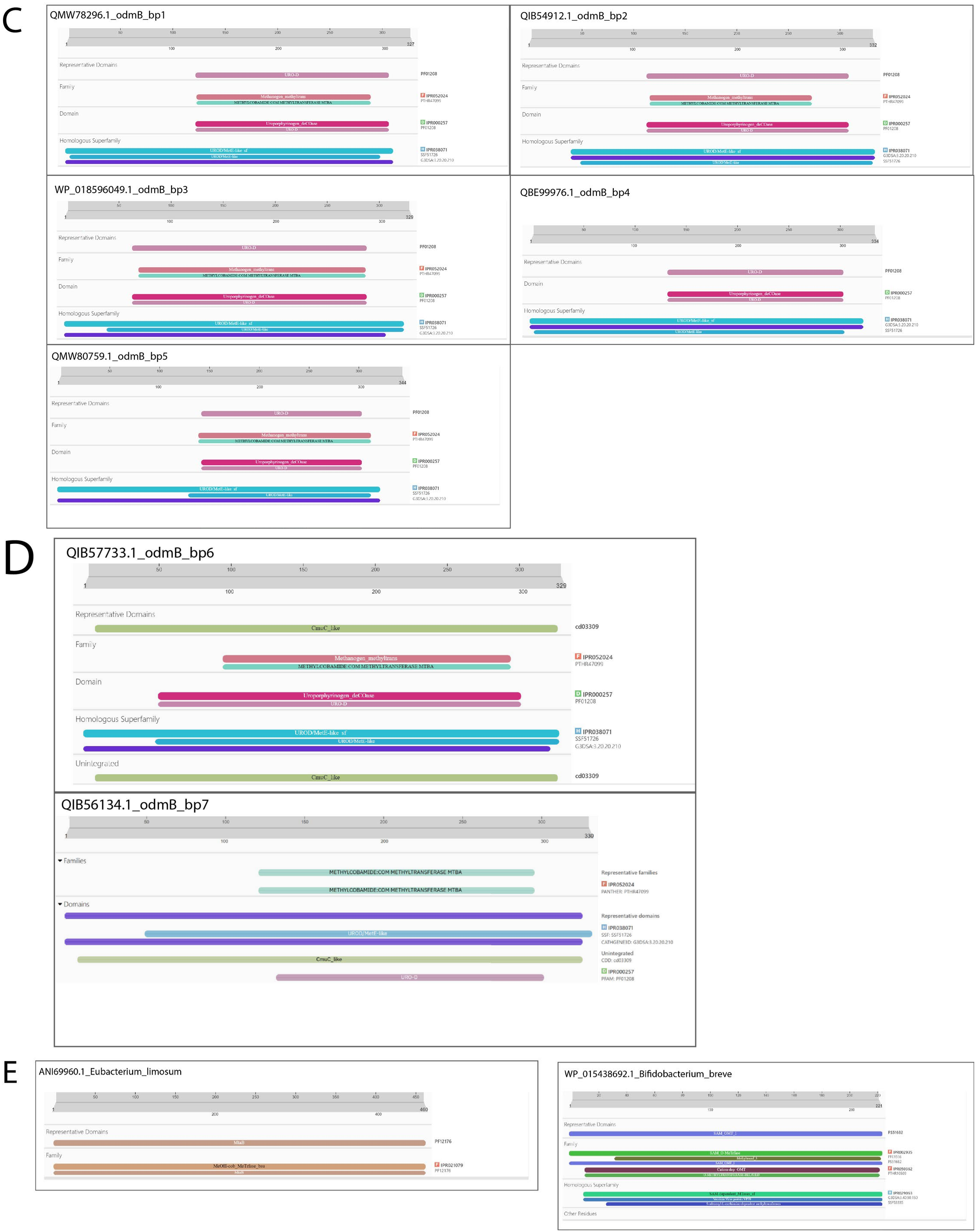
Domain architecture of reference and experimental methyltransferase-I proteins analyzed with Interpro^5^. **A.** MTI domain architecture of reference uroporphyrinogen-III-decarboxylase protein family methyltransferase-I from *Acetobacterium dehalogenans, Desulfitobacterium hafniense,* and *Blautia producta*. **B.** MTI domain architecture from uroporphyrinogen-III-decarboxylase protein family *M. thermoacetica.* **C.** *Blautia producta* proteins significantly overexpressed in cultures amended with lignin compared to H_2_/CO_2_ reductive acetogenesis. **D.** *Blautia producta* proteins significantly overexpressed in cultures amended with syringic acid compared to H_2_/CO_2_ reductive acetogenesis. **E.** Domain architectures of *Eubacterium limosum* MTI and *Bifidobacterium breve* O-demethylase reference sequences.

**Supplemental Figure 2.**
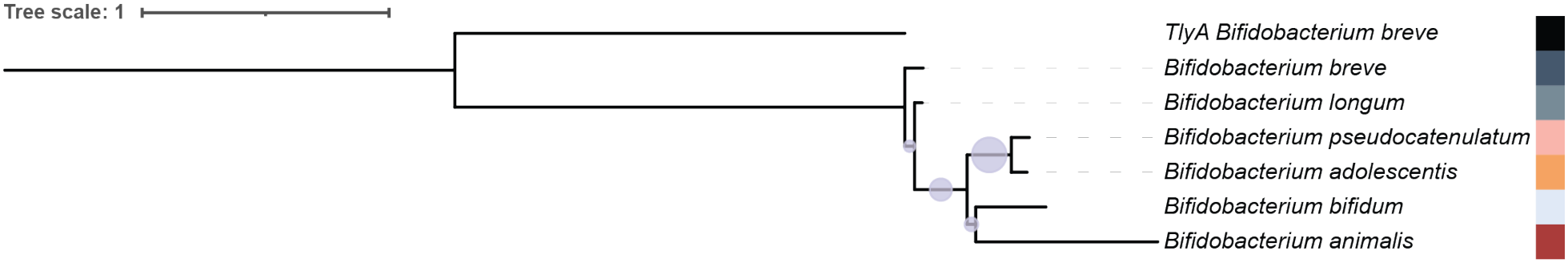
Phylogenetic tree of *B. breve* O-demethylase homologues in human gut isolate bacteria. Homologous sequences are colored by host species. *TlyA* was denoted as the outgroup and used to root the tree. Tree constructed with IQ-TREE^18^ and visualized using iTOL^19^.

